# KDM4 upregulation does not confer a therapeutic vulnerability in *IDH1/2*-mutant acute myeloid leukemia

**DOI:** 10.64898/2026.12.21.775970

**Authors:** Dominique Sternadt, Diego A. Pereira-Martins, Prodromos Chatzikyriakou, Jesse H. van der Velde, Lynn Quek, Gerwin A. Huls, Jan Jacob Schuringa

## Abstract

*IDH1/2* mutations define a subset of acute myeloid leukemia (AML) characterized by epigenetic and metabolic dysregulation. Here, using proteomic profiling of primary AML samples, we identified a profound upregulation of the α-ketoglutarate-dependent KDM4 histone demethylases in *IDH1/2*-mutant AML. To evaluate whether this represents a therapeutic vulnerability, we investigated multiple KDM4 inhibitors in *IDH2*-mutant AML models. While single-agent KDM4 inhibition exhibited modest activity, elevated KDM4 expression in *IDH2*-mutant samples did not confer greater sensitivity compared to wild-type counterparts, suggesting that this overexpression is not a vulnerability exclusive to *IDH2*-mutant samples.

**Highlights:**

- The family of histone demethylases KDM4 is upregulated in *IDH1/2* mutant AMLs
- KDM4 inhibition is not selective to *IDH2* mutant AMLs

## Introduction

Acute myeloid leukemia (AML) is a heterogeneous hematological malignancy driven by multiple genetic alterations, including somatic mutations in isocitrate dehydrogenase 1 and 2 (*IDH1/2*^mut^), occurring in about 15-20% of AML patients.^1–3^ These mutations confer a neomorphic activity, leading to the production of the oncometabolite (R)-2-hydroxyglutarate (2-HG) which competitively inhibits α-ketoglutarate (α-KG)-dependent dioxygenases, disrupting DNA and histone demethylation and promoting leukemogenesis. Targeted IDH1/2 inhibitors, such as ivosidenib, olutasidenib and enasidenib, significantly impacted the treatment of *IDH1/2*^mut^ patients. However, even though enasidenib achieves response of about 40% in relapse and refractory *IDH2*^mut^ AML^4,5^, relapse is frequent due to resistance mechanisms, including stemness phenotype, clonal evolution, and adaptive signalling,^6–8^ highlighting the need to identify new vulnerabilities in this subset of patients.

*IDH1/2* mutations are known to remodel the epigenetic landscape, partly through inhibition of TET2 which impacts on DNA demethylation, and Jumonji C (JmjC) domain-containing histone demethylases, including the KDM4 protein family.^9–12^ These proteins regulate chromatin structure and gene expression by demethylating lysine residues on histone proteins, particularly H3K9 and H3K36^13^. KDM4 is essential for healthy hematopoeisis^14^ and has also been implicated in the maintenance of leukemic transcriptional programs, self-renewal survival whereas genetic disruption impaired leukemia maintenance in MLL-AF9 models.^15^ Upregulation of KDM4 in *IDH1/2*^*mut*^ has been previously reported but whether this constitutes a therapeutic vulnerability remained unexplored. Here, we confirmed KDM4 upregulation in *IDH1/2*^*mut*^ AMLs using multiple published proteome cohorts and investigated sensitivity to pharmacological inhibition in this subset of patients.

## Methods

### *In vitro* culture conditions for cell lines and primary AML samples

All cell lines were maintained in a humidified incubator at 37°C and 5% CO_2_. TF1^wt^ (ATCC CRL-2003) and TF1 *IDH2*^R140Q^ (ATCC CRL-2003IG) cell lines (ATCC) were maintained in RPMI 1640 medium (Gibco) supplemented with 10% heat-inactivated fetal calf serum (FCS) (Sigma-Aldrich), 1% penicillin/streptomycin (PenStrep) (Gibco), 1% Sodium Pyruvate (ThermoFisher) and 5 ng/ml granulocyte-macrophage colony stimulating factor (GM-CSF). Primary AML samples were obtained after informed consent and approval by the Ethical Committee in accordance with the Declaration of Helsinki. The study was approved by the UMCG Medical Ethical Committee. Samples were thawed in newborn calf serum (NCS) supplemented with DNase I (20 Units/mL), 4 mM MgSO_4_ and heparin (5 Units/mL) and incubated at 37°C for 15 min. For *ex vivo* culture, mononuclear cells were maintained in IMDM supplemented with 20% FCS, 1% PenStrep, and 20 ng/ml granulocyte-colony stimulating factor (G-CSF), N-Plate and interleukin-3 (IL-3) at 37°C and 5% CO_2_.

### *Ex vivo* drug screening

Prior to *ex vivo* drug screening, primary samples were plated at a cellular density of 1.5 million cells/mL for 48 hours to remove apoptotic cells and retain the viable cells that remained after the thawing procedure. Cells were then washed once in IMDM with 20% FCS and plated at 1.5 × 10^5^ cells/mL in 48-well plates and treated with a dose-range of the different compounds (described in the figure legends) used to evaluate the cytotoxic effects on leukemic blasts. For cell lines, cells were plated in a confluence of 2-7.5 × 10^4^ cells/mL in 48-well or 96-well plates. Cells were treated with the KDM4 inhibitors IOX1 (KDM4C, KDM4E, KDM2A, KDM3A and KDM6B), SD497 (KDM4A) and ML324 (KDM4B) which were obtained from MedChemExpress. After treatment, cells were harvested and cytotoxicity in the different fractions of the bulk-treated primary AMLs and cell lines was analyzed by flow cytometry. Samples were resuspended in Annexin V-DAPI mix in media containing 10% FCS and 1x Annexin V binding buffer (BD Pharmigen). Fluorescence was measured on the BD LSRII, FACS Symphony A5 or MACSQuant X (Miltenyi Biotec) and subsequently analyzed using FlowJo (Tree Star, Inc).

### Differential expression analysis

Gene expression data were filtered to retain genes detected in at least 50% of samples. For genes with multiple entries, the protein/transcript with the highest mean expression across samples was retained. Differential expression between *IDH1/2*-mutant and wild-type was assessed using the limma package in R. Linear models were fitted for each gene and moderated statistics were calculated using empirical Bayes shrinkage. P-values were adjusted for multiple testing using the Benjamini-Hochberg false discovery rate (FDR) method. Results were visualized using the EnhancedVolcano package.

### Graphical representation and statistical analysis

Graphs and statistical analyses were performed using the EnhancedVolcano R package and GraphPad Prism 9 (GraphPad Software, Boston, USA). Statistical tests are specified in each figure legend, and only relevant comparisons were plotted.

## Results and Discussion

Despite the improvement in outcomes upon targeted therapies in patients with *IDH1/2* mutations, relapse remains a common outcome with limited treatment options, underscoring the need to identify new targetable vulnerabilities. We previously have demonstrated altered metabolic dependencies in *IDH1/2* mutant (*IDH1/2*^mut^) patients which led to a heightened sensitivity to metformin, an antidiabetic drug also known to inhibit complex I from the electron transport chain.^16^

Aiming to identify additional targets, we performed differential protein expression analysis using multiple proteome datasets previously generated by us^17,18^ and others^19,20^ (Figure 1A). We found that protein members of the KDM4 family (KDM4A/B/C) were significantly upregulated in this subset of patients, in line with previous observations^19,20^ (Figure 1B-E). To validate this in an isogenic model, we analyzed the transcriptome of TF1 cells harboring an *IDH2*^R140Q^ mutation versus wild type (TF1^wt^).^16^ All three isoforms were upregulated in the mutant setting, albeit that only *KDM4C* upregulation reached statistical significance (Figure 1F). This distinction between transcriptome and proteome data was previously noted and likely reflects the contribution of posttranscriptional modifications in regulating KDM4 protein levels.^19^ Given that *IDH1/2* mutations drive accumulation of (R)-2-hydroxygluatate (2-HG), a competitive antagonist of alpha-ketoglutarate (αKG)-dependent enzymes, we previously quantified both metabolites.^16^ Primary *IDH1/2*^mut^ samples and TF1 *IDH2*^R140Q^ exhibited markedly elevated 2-HG levels, as expected, while primary samples also showed reduced αKG compared to wild-type (Figure 1G-H). TF1 cell line models mirrored this trend, albeit to a lesser extent (Figure 1I). The abundance of KDM4 protein positively correlated with 2-HG, suggesting a link between oncometabolite accumulation and KDM4 upregulation (Figure 1J). Indeed, 2-HG is known to have distinct specificities to histone demethylases, whereas KDM6A seems to be most sensitive to 2-HG inhibition, followed by KDM4A and KDM4B.^12,21^ As KDM4 activity is redundant in the context of healthy hematopoiesis,^14^ the distinct specificities in which 2-HG inhibits αKG-dependent enzymes suggests that *IDH1/2* mutant AMLs need to maintain a level of histone demethylase activity and thus might promote the upregulation of such enzymes. Indeed, overexpression of mutant IDH1 protein in K562 cells is enough to promote KDM4 expression,^19^ and this might be partially due to a compensatory mechanism mediated by 2-HG specific inhibition.

**Figure 1.**
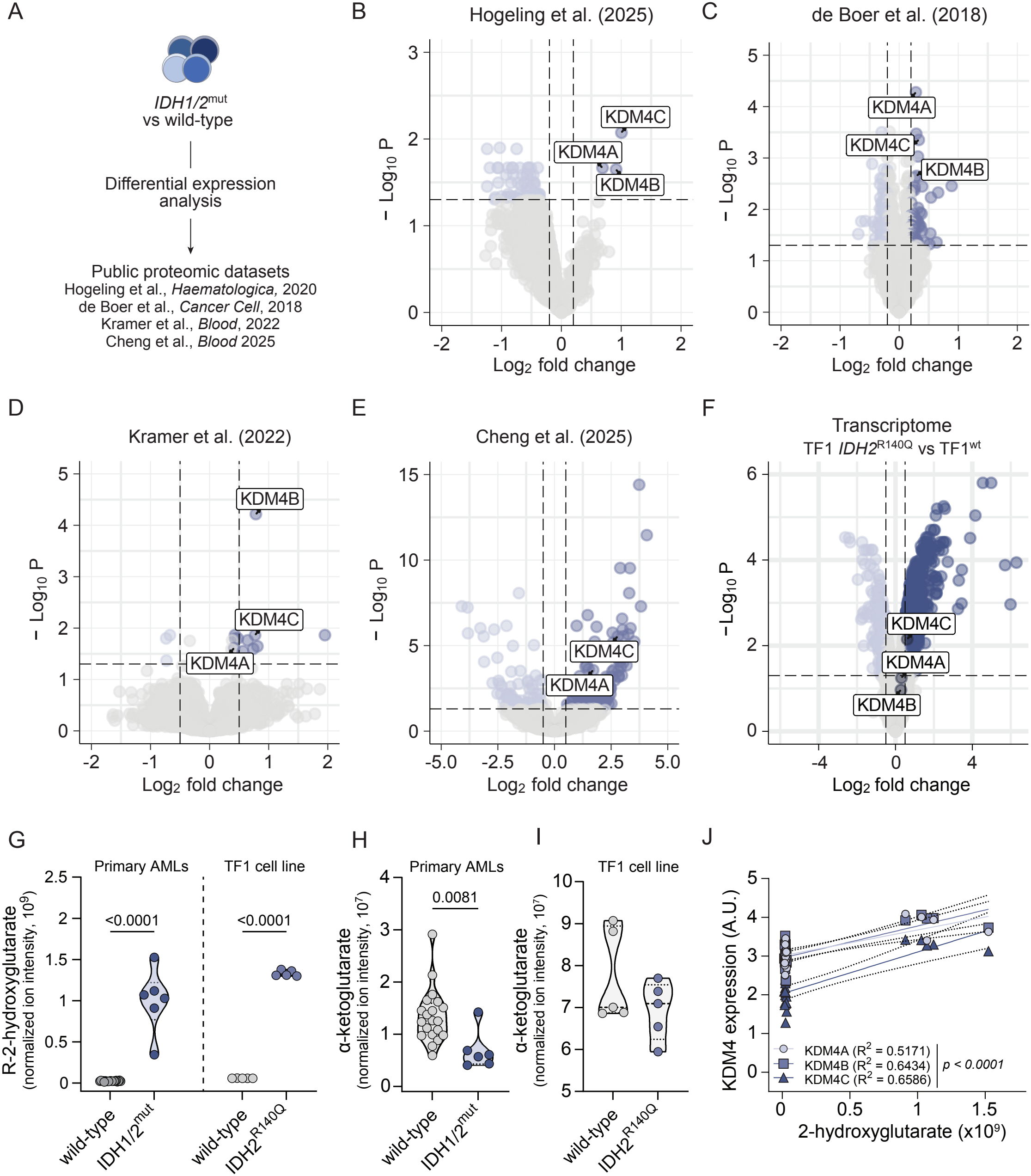
KDM4 family proteins are upregulated in *IDH1/2* mutant AMLs. (A) Overview of the approach taken to identify targetable vulnerabilities in *IDH1/2* mutant AMLs. (B) Volcano plot depicting differential protein abundance comparing *IDH1/2*^mut^ (n=7) vs wild-type (n=23) from our previously published label-free quantitative proteome from CD34^+^-enriched primary AML samples (8,365 proteins).^17^ Significance is depicted by blue color shades (log_2_ fold-change > 0.5 or < -0.5, adjusted p-value < 0.05). (C) Volcano plot depicting differential protein abundance comparing *IDH1/2*^mut^ (n=9) vs wild-type (n=35) from our previously published label-free quantitative proteome from CD34^+^-enriched primary AML samples (7,235 proteins).^18^ Significantly downregulated proteins are depicted in light blue (log_2_ fold-change < -0.2, nominal p-value < 0.05) and upregulated proteins, in dark blue (log_2_ fold-change > 0.2, nominal p-value < 0.05). (D) Volcano plot depicting differential protein abundance comparing *IDH1/2*^mut^ (n=9) vs wild-type (n=35) from a previously published tandem mass tag (TMT) proteome from primary AML samples (10,651 proteins).^19^ Significantly downregulated proteins are depicted in grey (log_2_ fold-change < -0.4, adjusted p-value < 0.05) and upregulated proteins, in purple (log_2_ fold-change > 0.4, adjusted p-value < 0.05). (E) Volcano plot depicting differential protein abundance comparing *IDH1/2*^mut^ (n=62) vs wild-type (n=287) from a previously published proteome from primary AML samples (10,005 proteins).^20^ Significantly downregulated proteins are depicted in light blue (log_2_ fold-change < -0.4, adjusted p-value < 0.05) and upregulated proteins, in dark blue (log_2_ fold-change > 0.4, adjusted p-value < 0.05). (F) Volcano plot depicting differently expressed genes (10,121 genes) in *IDH2*^R140Q^ compared to TF1^wt^.^16^ In dark blue, upregulated genes (log_2_ fold-change > 0.5, adjusted p-value < 0.05) and light blue, downregulated genes (log_2_ fold-change < -0.5, adjusted p-value < 0.05). (G) R-2-hydroxyglutarate (R-2-HG) levels previously measured by LC-MS/MS comparing primary AMLs (wt, n=20 and *IDH1/2*^mut^, n=6) and TF1 cell lines (n=5, technical replicates).^16^ (H) alpha-ketoglutarate levels previously measured by LC-MS/MS in primary AML samples (wt, n=20 and *IDH1/2*^mut^, n=6).^16^ (I) alpha-ketoglutarate levels previously measured by LC-MS/MS in TF1 *IDH2*^R140Q^ and TF1^wt^ cells.^16^ (J) Linear correlation between different KDM4 protein abundance and 2-HG levels across primary AML samples (wt, n=20 and *IDH1/2*^mut^, n=6). R-squared and p-value are depicted in the graph. (G) Two-way ANOVA Tukey’s multiple comparisons test. (H) Unpaired t-test. Each dot represents a patient. (I) Unpaired t-test. (J) Simple linear correlation.

We next assessed whether pharmacologic KDM4 inhibition constitutes a therapeutic vulnerability by testing three reported KDM4 inhibitors, IOX1, ML324 and SD497 in TF1^wt^ and *IDH2*^R140Q^ cell lines and in a genetically diverse panel of primary *IDH2*^mut^ AMLs (*IDH2*-mutant: n=12; wild-type: n=4) (Figure 2A-B). Across all compounds, TF1 mutant cells displayed slightly reduced sensitivity, reflected by higher IC_50_ values (Figure 2C-E), except to IOX1 possibly due to its broader spectrum activity.^22^ Primary *IDH2*^mut^ samples were significantly more resistant to both IOX1 and SD497 compared to wild-type counterparts (Figure 2E-K). Of note, TF1 *IDH2*^R140Q^ cells showed less pronounced effects compared to primary AML samples possibly due to the discordance between 2-HG/αKG ratio, as TF1 *IDH2*^R140Q^ cells maintained αKG levels similar to TF1^wt^ cells (Figure 1I). Although we did not further investigate this discordance, it is possible that alternative adaptation mechanisms to maintain αKG pool were necessary in the establishment of the TF1 cell line and might impact in both susceptibility to the inhibitors and KDM4 protein levels itself, which we did not confirm due to the lack of proteome availability. These findings indicate that while KDM4 enzymes are pharmacologically targetable, inhibition alone does not selectively eliminate *IDH2*^mut^ cells.

**Figure 2.**
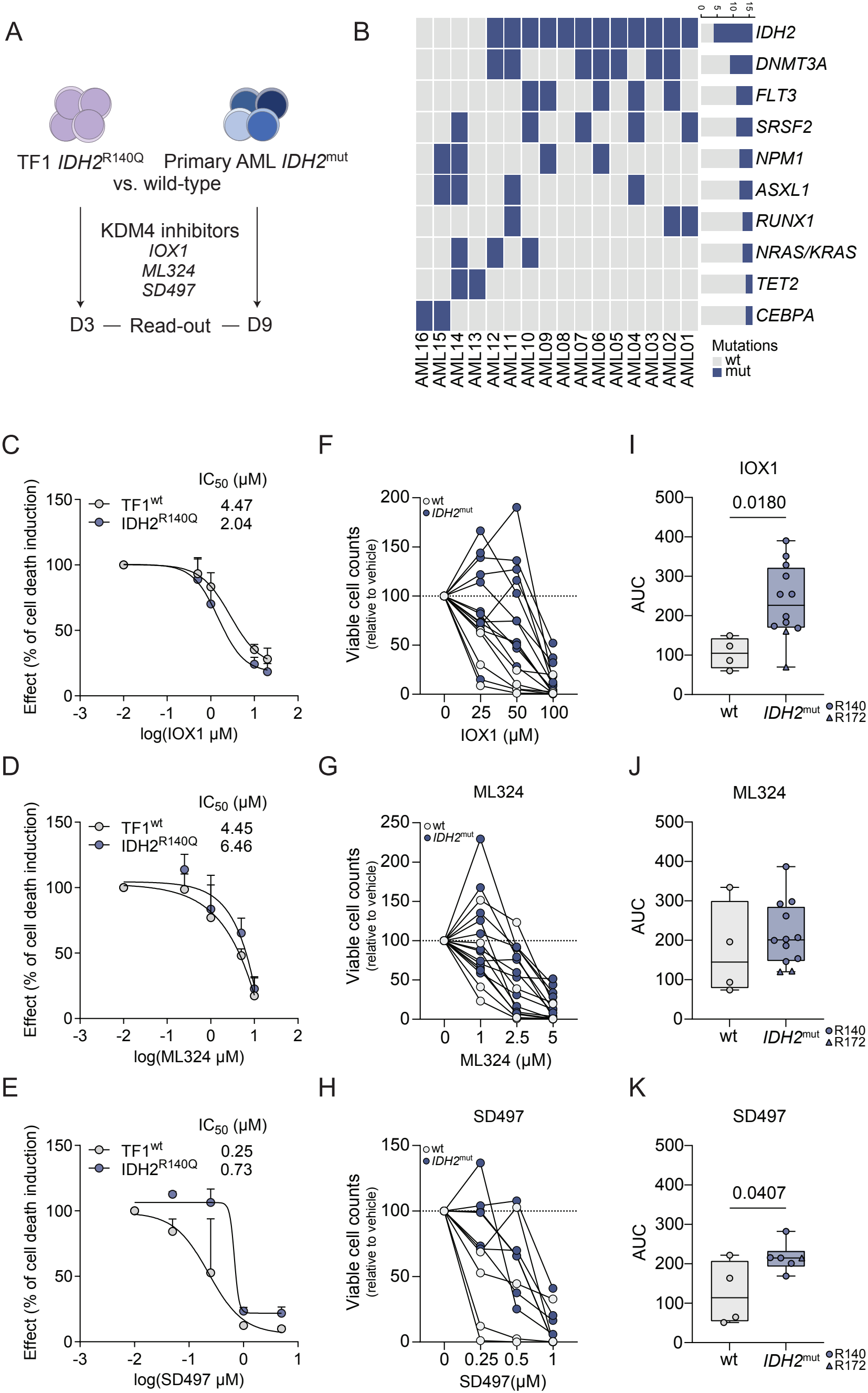
High KDM4 expression in *IDH1/2* mutant AML does not translate to increased inhibitor sensitivity. (A) Overview of the approach taken to perform the drug screening in primary IDH2 samples and TF1 cell line. (B) Mutational status from the 16 primary AML samples used in this study depicted in grey for wild-type and blue for a mutation in that specific gene. For each KDM4 inhibitor, IC50 values after 72h-treatment in TF1^wt^ and *IDH2*^R140Q^ cells with (C) IOX1 (n=4), (D) ML324 (n=4), and (E) SD497 (n=2); normalized viable cell counts from primary AML samples harboring *IDH2* mutations or wild-type after 9 days of treatment with (F) IOX1, (G) ML324 and, (H) SD497 and respective AUC values with (I) IOX1, (J) ML324, and (K) SD497. Each dot represents a patient and for the *IDH2*^mut^ patients, circles represent the presence of R140 mutation; and triangles, the R172 mutation. (I-K) Unpaired t-test.

Altogether, we showed that KDM4 family proteins are upregulated in *IDH1/2*-mutated AMLs and correlate with 2-HG levels, which can perturb multiple αKG-dependent chromatin regulators, providing a connection between metabolic alterations and disrupted epigenetic dependencies.

Aberrant KDM4 expression has been implicated in multiple cancers and is thought to promote transcriptional programs that support proliferation and oncogenic cell states.^13,23,24^ However, higher KDM4 expression did not translate into increased sensitivity to KDM4 inhibitors as monotherapy. In our *ex vivo* assays, *IDH2*^mut^ samples were slightly less responsive compared to wild-type counterparts, indicating that KDM4 upregulation alone is insufficient to predict vulnerability to KDM4 inhibitors and suggests that compensatory pathways or chromatin state may buffer against isolated KDM4 blockade. This disconnection between expression and functional dependency aligns with the reported hypermethylated state in *IDH2*^mut^ models^10,11^ which is compatible with impaired αKG-dependent demethylase activity under high 2-HG/low αKG conditions, potentially limiting functional KDM4 activity despite increased expression. Importantly, the absence of preferential sensitivity in *IDH2*^mut^ samples does not diminish the broader therapeutic potential of KDM4 inhibition in AML. KDM4 inhibitors reduced viability across all samples, suggesting that their activity is not restricted to *IDH2*^mut^ disease and may reflect a shared reliance on KDM4-mediated processes. Therefore, this broad *ex vivo* activity warrants further evaluation of KDM4 inhibition as a therapeutic strategy in AML, with careful assessment of efficacy, selectivity, and safety.

## Acknowledgements

This work was supported by a Dutch Cancer Foundation grant (KWF-12910) awarded to J.J.S. J.J.H.V. is funded by the Dutch Research Council by a grant OCENW.M.21.213

## Author contributions

D.S., D.A.P.M, P.C., J.J.H.V., performed research; D.S., D.A.P.M, P.C., J.J.H.V., L.Q., G.A.H. and J.J.S. discussed and analyzed data. D.S. and J.J.S. conceptualized the study and wrote the manuscript; and all authors edited and approved the manuscript.

## References

1. Zarnegar-Lumley, S. et al. Characteristics and prognostic impact of IDH mutations in AML: a COG, SWOG, and ECOG analysis. Blood Adv. 7, 5941–5953 (2023).

2. Bill, M. et al. Impact of IDH1 and IDH2 mutation detection at diagnosis and in remission in patients with AML receiving allogeneic transplantation. Blood Adv. 7, 436–444 (2023).

3. Dinardo, C. D. et al. Characteristics, clinical outcome, and prognostic significance of IDH mutations in AML. Am. J. Hematol. 90, 732–736 (2015).

4. Stein, E. M. et al. Molecular remission and response patterns in patients with mutant-IDH2 acute myeloid leukemia treated with enasidenib. Blood 133, 676–687 (2019).

5. Stein, E. M. et al. Enasidenib in mutant IDH2 relapsed or refractory acute myeloid leukemia. Blood 130, 722–731 (2017).

6. Short, N. J. et al. Advances in the treatment of acute myeloid leukemia: New drugs and new challenges. Cancer Discov. 10, 506–525 (2020).

7. Gabellier, L., Bosetta, E., Heiblig, M. & Sarry, J. E. Metabolism and therapeutic response in acute myeloid leukemia with IDH1/2 mutations. Trends in Cancer vol. 11 475–490 Preprint at 10.1016/j.trecan.2025.01.011 (2025).

8. Intlekofer, A. M. et al. Acquired resistance to IDH inhibition through trans or cis dimer-interface mutations. Nature 559, 125–129 (2018).

9. Lu, C. et al. IDH mutation impairs histone demethylation and results in a block to cell differentiation. Nature 483, 474–478 (2012).

10. Xu, W. et al. Oncometabolite 2-hydroxyglutarate is a competitive inhibitor of α-ketoglutarate-dependent dioxygenases. Cancer Cell 19, 17–30 (2011).

11. Figueroa, M. E. et al. Leukemic IDH1 and IDH2 Mutations Result in a Hypermethylation Phenotype, Disrupt TET2 Function, and Impair Hematopoietic Differentiation. Cancer Cell 18, 553–567 (2010).

12. Chowdhury, R. et al. The oncometabolite 2-hydroxyglutarate inhibits histone lysine demethylases. EMBO Rep. 12, 463–469 (2011).

13. Jiang, Y., Liu, L. & Yang, Z. Q. KDM4 Demethylases: Structure, Function, and Inhibitors. in Advances in Experimental Medicine and Biology vol. 1433 87–111 (Springer, 2023).

14. Agger, K. et al. The KDM4/JMJD2 histone demethylases are required for hematopoietic stem cell maintenance. Blood 134, 1154–1158 (2019).

15. Agger, K. et al. Jmjd2/Kdm4 demethylases are required for expression of Il3ra and survival of acute myeloid leukemia cells. Genes Dev. 30, 1278–1288 (2016).

16. Sternadt, D. et al. Metformin induces ferroptosis associated with lipidomic remodeling in AML. Blood Adv. 10, 733–747 (2026).

17. Hogeling, S. M. et al. Bleximenib, the novel menin-KMT2A inhibitor JNJ-75276617, impairs long-term proliferation and immune evasion in acute myeloid leukemia. Haematologica 110, 1278–1291 (2025).

18. de Boer, B. et al. Prospective Isolation and Characterization of Genetically and Functionally Distinct AML Subclones. Cancer Cell 34, 674–689.e8 (2018).

19. Kramer, M. H. et al. Proteomic and phosphoproteomic landscapes of acute myeloid leukemia. Blood 140, 1533–1548 (2022).

20. Cheng, W.-Y. et al. Proteomic subtypes enrich current acute myeloid leukemia nomenclature and reflect intrinsic pathogenesis alongside aging. Blood 146, 2681–2695 (2025).

21. Laukka, T., Myllykoski, M., Looper, R. E. & Koivunen, P. Cancer-associated 2-oxoglutarate analogues modify histone methylation by inhibiting histone lysine demethylases. J. Mol. Biol. 430, 3081–3092 (2018).

22. Das, N. D., Niwa, H. & Umehara, T. Chemical Inhibitors Targeting the Histone Lysine Demethylase Families with Potential for Drug Discovery. Epigenomes vol. 7 Preprint at 10.3390/epigenomes7010007 (2023).

23. Lee, D. H. et al. Histone demethylase KDM4C controls tumorigenesis of glioblastoma by epigenetically regulating p53 and c-Myc. Cell Death Dis. 12, (2021).

24. Varghese, B., Del Gaudio, N., Cobellis, G., Altucci, L. & Nebbioso, A. KDM4 Involvement in Breast Cancer and Possible Therapeutic Approaches. Frontiers in Oncology vol. 11 Preprint at 10.3389/fonc.2021.750315 (2021).

